# Rank correlation conceals the numerical instability of gene lists reported by virtual-cell models

**DOI:** 10.64898/2026.12.05.771555

**Authors:** Oscar Kuang-Sheng Lee

**Affiliations:** Department of Orthopaedic Surgery and Department of Biotechnology Medicine, MacKay Memorial Hospital, No. 92, Sec. 2, Zhongshan N. Rd., Zhongshan District, Taipei 104217, Taiwan

**Keywords:** Virtual cell models, foundation models, perturbation prediction, numerical precision, reproducibility, benchmarking

## Abstract

Benchmarks of virtual-cell models report correlations between predicted and measured profiles, but users act on the genes a model names. For CellGemma, a generative perturbation model, changing numerical precision leaves rank correlation above 0.94 in every input cell while the named gene set changes, with Jaccard agreement near 0.30 on motor-neuron inputs and 0.52 on K562 inputs. A second token-emitting model is more stable, and a fitted linear baseline, far shallower in computation, is unaffected by precision or batch size. In both token emitters, wider selection margins accompany more stable lists. Half-precision inference fails outright for Gemma 4 models.

## Background

Whether foundation models of cellular perturbation response outperform deliberately simple baselines is actively contested. A benchmark of five such models with two task-specific deep learning methods found that none consistently beat mean, linear or additive predictors [1]; a larger survey of pretrained embeddings reported that some models do improve on those baselines, though the gain was dataset-dependent rather than uniform [2]; and a framework for evaluating virtual-cell models has since argued that complex methods often still fail to surpass simple linear floors [3]. A published rebuttal holds that these conclusions are an artefact of metric calibration, and that under calibrated metrics deep learning models do outperform uninformative baselines [4], which places the choice of metric at the centre of the dispute. That dispute concerns accuracy. It presumes, without examining, that the quantity under comparison is stable.

The quantity is usually a correlation between predicted and measured profiles. What a biologist acts on is not a profile but a list of named genes. We asked whether the two track one another under choices practitioners treat as implementation detail rather than experimental conditions: the floating-point precision of inference and the batch size at which predictions are generated. The analogous question for single-cell differential expression, whether the unit of replication is respected, proved consequential enough to invalidate a body of published findings [5], which is reason to ask this one before building on these models.

## Results and discussion

### Precision and batch size reorder the gene list CellGemma reports

We measured three systems under one protocol: CellGemma (google/cellgemma-e4b) [6], an open-weights model in the Gemma 4 family that encodes a cell as a ranked sentence of gene tokens and emits named genes; C2S-Pythia-1b [7, 8], which also represents a cell as a sentence of gene symbols but is not built on a Gemma backbone; and the linear perturbation baseline of Ahlmann-Eltze and colleagues [1], fitted to the Replogle K562 Perturb-seq screen [9], which emits no tokens. Inputs were five control profiles, three from motor neurons and two from K562 cells. All measurements used one NVIDIA RTX A6000 with fixed weights, greedy decoding and identical inputs; only precision and batch size varied. Because the two input types behaved differently throughout, results are reported for each type, since a pooled value would describe neither.

For CellGemma, Spearman correlation between BF16 and FP32 predictions lies between 0.947 and 0.972 in every input cell, which would ordinarily be read as interchangeability. The gene sets the model actually names agree far less: the Jaccard index is 0.30 on motor-neuron inputs and 0.52 on K562 inputs, and for upregulated genes alone 0.26 and 0.35 (Table 1). The spread within a type is wide, from 0.15 to 0.42 across the three motor-neuron inputs, so a single-cell measurement could have given almost any answer. Batching behaves the same way. Predicting a cell alone against predicting it within a batch of 32 leaves rank correlation at 0.992 for both input types, while set agreement is 0.46 on motor-neuron inputs and 0.56 on K562 inputs. Batch 16 and batch 32 agree with each other at 0.50 and 0.57, scarcely better than either agrees with unbatched inference, so the lists do not converge as batch size grows, and gene lists generated at different batch sizes are not like-for-like.

**Table 1.** Agreement of each model with itself under a change of precision or batch size, matched protocol, three motor-neuron and two K562 input cells; values are means over the cells of each type. Jaccard is over the combined reported set, which for the linear baseline is the top 100 genes in each direction; top-50 is over the first fifty ranked upregulated genes (n.m., not measured). The linear baseline does not read the input cell, so it contributes one prediction per queried perturbation: FUS, queried for the motor-neuron inputs, and MYC, queried for the K562 inputs. The final column is the gap between what a rank statistic reports and what the gene list does.

| **Model** | **Inputs** | **Change** | **Spearman** | **Jaccard** | **top-50** | **ρ − Jaccard** |
|---|---|---|---|---|---|---|
| CellGemma | motor neuron | BF16 → FP32 | 0.956 | 0.304 | 0.453 | 0.652 |
| CellGemma | K562 | BF16 → FP32 | 0.971 | 0.516 | 0.780 | 0.455 |
| CellGemma | motor neuron | batch 1 → 32 | 0.992 | 0.458 | 0.627 | 0.534 |
| CellGemma | K562 | batch 1 → 32 | 0.992 | 0.560 | 0.730 | 0.431 |
| CellGemma | motor neuron | batch 16 → 32 | 0.992 | 0.495 | 0.613 | 0.497 |
| CellGemma | K562 | batch 16 → 32 | 0.992 | 0.568 | 0.820 | 0.424 |
| C2S-Pythia-1b | motor neuron | BF16 → FP32 | 0.789 | 0.654 | 0.813 | 0.136 |
| C2S-Pythia-1b | K562 | BF16 → FP32 | 0.920 | 0.838 | 1.000 | 0.082 |
| C2S-Pythia-1b | both | batch 1 → 16 | 1.000 | 1.000 | 1.000 | 0.000 |
| C2S-Pythia-1b | motor neuron | batch 1 → 32 | 0.872 | 0.886 | 0.913 | −0.013 |
| C2S-Pythia-1b | K562 | batch 1 → 32 | 0.974 | 0.967 | 0.950 | 0.007 |
| Linear baseline | FUS query | BF16 → FP32 | 1.000 | 0.980 | n.m. | 0.020 |
| Linear baseline | MYC query | BF16 → FP32 | 1.000 | 1.000 | n.m. | 0.000 |
| Linear baseline | both | batch 1 → 16 | 1.000 | 1.000 | n.m. | 0.000 |

### Stability differs across models, and the comparison does not isolate token emission

A natural reading is that the instability arises where a discrete emission is read off a continuous computation: small numerical differences flip argmax decisions at near-ties in the token vocabulary, changing which gene tokens are emitted while the underlying profile barely moves.

To examine this we compared CellGemma with the second token emitter and with the continuous linear baseline, which represents each perturbation through the principal components of the training response matrix, with the number of components and the ridge penalty chosen by cross-validation (Methods). An earlier comparator, a single slope and intercept relating log-fold change to control expression across all genes, has been withdrawn: it ignores the identity of the perturbation, and its top-k list was decided by tie-breaking within a plateau of unexpressed genes, which says nothing about how a fitted predictor behaves.

The three models separate clearly (Table 1). CellGemma is the least stable. C2S-Pythia is intermediate: across precisions it agrees with itself at 0.65 on motor-neuron inputs, falling to 0.37 for one donor line, and at 0.84 on K562 inputs; its output is identical between unbatched inference and batch 16 and departs only at batch 32. Its rank correlation falls together with its gene-set agreement, so for this model the rank statistic does not conceal the change. The linear baseline is unaffected. Its rank correlation across precisions is 1.0000, its top 100 upregulated genes are identical, its top 100 downregulated genes differ by two genes for one perturbation and by none for the other, and batch size changes nothing. This holds although BF16 reduces its 8,563 distinct predicted values to about 1,665, so quantisation by itself does not reorder the leading ranks of a list.

The ordering, CellGemma, then C2S-Pythia, then the linear baseline, is consistent with discrete emission contributing to the effect, but this comparison cannot establish it, because the models differ in more than their readout. CellGemma passes each input through 42 decoder layers and around a thousand generation steps, whereas the linear baseline applies a few matrix products, so the rounding error each accumulates differs by orders of magnitude. The linear baseline is also blind to the input cell: it predicts one response per perturbation, so the five inputs yield only two independent predictions. Separating readout from depth would require a continuous predictor of comparable depth, which we have not tested.

### Selection margins

The relevant margin is the separation at the point of selection, measured against the numerical perturbation the model is subjected to: wherever a selection is applied to values whose separation is comparable to that perturbation, the reported list can change. We measured these margins under teacher forcing on a fixed context for the token emitters, and at the top-100 boundary for the linear baseline (Table 2).

**Table 2.** Selection margins. For the token emitters the margin is the gap between the top logit and the runner-up at each decision, measured under teacher forcing on a fixed context, and the perturbation is the change induced by moving from BF16 to FP32 at the same point in the computation. For the linear baseline the margin is the gap between the 100th and 101st ranked predicted values in each direction, and the perturbation is the BF16-versus-FP32 difference at those positions. MN, motor neuron.

| **Model** | **Quantity measured** | **Median margin by input** | **Median margin, pooled (IQR)** | **Perturbation** | **Below perturbation** |
|---|---|---|---|---|---|
| CellGemma | gene-token margin | MN 0.312; K562 0.375 | 0.359 (0.125–0.750) | 0.433 (median) | 60.7% of decisions |
| C2S-Pythia-1b | full-vocabulary margin | MN 0.500; K562 0.750 | 0.625 (0.125–2.375) | 0.465 (median) | 46.6% of decisions |
| Linear baseline | gap at top-100 boundary, FP32 | FUS 0.9–5.5 × 10<sup>−4</sup>; MYC 2.3–6.7 × 10<sup>−4</sup> | — | 1.6–4.8 × 10<sup>−4</sup> (at boundary) | 1 of 4 boundaries |

Within each token emitter, margin is consistent with the difference between input types. For both models the type with the wider median margin gives the more stable list, CellGemma’s margin being 0.312 on motor-neuron inputs and 0.375 on K562 inputs and C2S-Pythia’s 0.500 and 0.750, in the same order as their Jaccard indices. Between the two emitters the order also holds: C2S-Pythia has the wider margins, the smaller fraction of decisions below the numerical perturbation, and the greater stability. With two input types per model this is a direction, not a fitted relationship.

The linear baseline shows that a narrow margin alone does not produce the effect. Its boundary gaps are of the same order as the perturbation it is subjected to, and in half precision its values are quantised so that adjacent genes within its top 101 are sometimes tied. Where a boundary gap fell below the perturbation, for the downregulated list of one perturbation, two genes changed places, and nowhere else did anything change. A plausible reason is the form of the readout. In a top-k selection over a fixed vector a near-tie at the boundary exchanges one or two genes and the rest of the list is untouched, whereas in autoregressive emission a flipped token becomes part of the context for every later step, so a single flip can redirect the remainder of the sequence. This would account for the size of CellGemma’s effect relative to its margins, but we have not measured how far a flip propagates, and we present it as a hypothesis rather than a finding.

### Half precision is unavailable for Gemma 4 models specifically

Inference in FP16 does not degrade for CellGemma; it fails outright, with every one of 6,209,280 output logits non-finite. Forward hooks on all 860 module calls of a single pass localise the failure. Tensors upstream remain finite, including the attention projections at a maximum absolute value of 6,264 and the gate and up projections of the first decoder layer at 888 and 1,194. The first non-finite value appears at the down-projection of decoder layer 0, whose inputs are already non-finite, so the offending operation is the elementwise gated product of the multilayer perceptron, whose layer-0 magnitude of approximately 1.06 × 10^6^ exceeds the FP16 maximum of 65,504 roughly sixteenfold. In BF16 on the same input this product reaches 3.03 × 10^7^, and 12 of 42 layers exceed the FP16 ceiling.

Controls place the cause precisely. Stock Gemma 4 weights in FP16 on the same stack likewise return entirely non-finite logits, so the behaviour belongs to the model family. A randomly initialised model of identical configuration runs in FP16 without incident, its activations peaking at 6.57, so the architecture is not unconditionally unsafe and the overflow follows from the activation scale the weights acquired in training. Automatic mixed precision does not rescue it, and the failure is unchanged across two transformers releases. C2S-Pythia runs in FP16 without difficulty, so the constraint is specific to Gemma 4 rather than general to models of this kind. These models are in effect BF16-only, and FP16 should be excluded from precision comparisons rather than reported as a poorly performing arm.

### Implications

Evaluations of such models should report agreement between named gene sets, by Jaccard index or top-k overlap, alongside any continuous statistic. A rank correlation above 0.94 coexists here with gene-set agreement near 0.30 on one input type, and only the latter describes what a user experiences. The calibration critique and the present one are not alternatives: that critique asks whether a continuous metric separates signal from noise and repairs it, whereas the question here is whether the named set is stable enough to be worth measuring at all, which no choice of continuous statistic addresses. Precision and batch size belong in the reported operating point, as a random seed does, and results obtained at different settings should not be pooled. Results should also be reported by input type, because pooling two types here produced values that described neither, and robustness claims drawn from a single input cell are unreliable, since these quantities vary severalfold across cells of one type. Selection margins are cheap to measure in a single pass and are worth reporting, with the caveat that they indicate the direction of the effect rather than its magnitude.

None of this is evidence that any of these models is inaccurate. Accuracy against measured perturbation responses is a separate question, and the contested one [1–3]; the present measurements do not address it. What they establish is narrower and prior to it. The output of a generative model of this kind is not stable under changes that current practice treats as invisible, and the statistic most often reported would not have revealed it.

## Conclusions

Changing numerical precision or batch size reorders the gene list that CellGemma reports while leaving rank correlation almost unchanged, and the size of the effect depends on the input cell type. A second token emitter is more stable and a fitted linear baseline is unaffected, an ordering consistent with a contribution from autoregressive emission but confounded with the depth of computation. Selection margin follows the direction of the effect within and between the token emitters. Precision, batch size and input type are coordinates of the operating point, and named-gene agreement should be reported alongside continuous statistics whenever such models are compared.

## Methods

Measurements used a single NVIDIA RTX A6000 (49,140 MiB, driver 550.163.01) with CUDA 12.4, cuDNN 90100, PyTorch 2.6.0+cu124 and transformers 5.20.2. Models were google/cellgemma-e4b at revision 6212145e0131d3744171739ea5232afc6aaa7c76 and vandijklab/C2S-Scale-Pythia-1b-pt at revision 830e4689d4238bbb5e2ec9a89b76e6a6d48061db, each verified by SHA-256 against the published weights. Prompts followed each model’s published format, and decoding was greedy, so no sampling seed applies. Generation at batch sizes 16 and 32 was identical across two runs with the same settings, but one batch-1 BF16 generation of CellGemma on 4 December 2026 diverged at the token level from a second run with the same settings, for reasons we could not identify. Using the other run would move CellGemma’s BF16-versus-FP32 Jaccard index by 0.041 overall (0.050 on motor-neuron inputs and 0.027 on K562 inputs) and its batch 1 versus 32 index by 0.008. All CellGemma values reported here come from a single run.

Five input cells were used throughout: three bulk preparations of iPSC-derived motor neurons from three donor lines, taken as scramble controls from GSE349169 and scaled to the decoder reference total of 12,142 before log1p transformation, and two single K562 control cells bundled with CellGemma, covering 18,238 genes. For the token-emitting models the reported set is the symbols the model emitted and the decoder could use; for the linear baseline it is the top 100 genes of the predicted vector in each direction. Jaccard indices were computed over those sets and top-k overlap over the first k ranked upregulated genes.

The linear baseline followed Ahlmann-Eltze and colleagues [1]. With b the per-gene mean of the training responses, G the leading K principal components of the centred response matrix Y − b, and P the rows of G for the perturbed genes, the coefficient matrix was W = (G^T^G + λI)^−1^ G^T^(Y − b) P (P^T^P + λI)^−1^, and the prediction for a perturbation t was b + G W G[t]^T^. It was fitted on the training split of the Replogle K562 Perturb-seq data [9], comprising 8,563 genes and 1,480 perturbations after excluding the evaluated targets and 128 perturbations whose target gene was absent from the measured set. K ∈ {5, 10, 20, 50} and λ ∈ {0.01, 0.1, 1, 10} were chosen by cross-validation (K = 20, λ = 0.01; held-out Pearson correlation 0.151, against 0.129 at the published default). The design was fixed in writing before fitting. Because the baseline does not read the input cell, each input was assigned the perturbation queried for it in the generative models, FUS for the motor-neuron inputs and MYC for the K562 inputs, and the same fitted model was evaluated in BF16 and FP32 and at batch sizes 1 and 16.

Margins were measured under teacher forcing on a fixed BF16 context over 512 positions per input cell, so that the two precisions are compared at the same point in the computation rather than along sequences that have already diverged; an earlier free-running measurement inflated the apparent perturbation and was discarded. For the token emitters the margin is the gap between the top logit and the runner-up at each decision; for the linear baseline it is the gap between the 100th and 101st ranked values at each boundary.

Layerwise instrumentation recorded, for all 860 module calls of one forward pass, whether the output contained non-finite values, its maximum absolute value, and whether its inputs were already non-finite. The half-precision controls comprised stock google/gemma-4-26B-A4B-it sharded across two devices, a randomly initialised model of identical configuration, automatic mixed precision applied over BF16 weights, and repetition under transformers 5.19.0 in an isolated environment.

Four limitations are stated rather than corrected. The three systems differ in output granularity and in the length of their reported lists, which the Jaccard denominator does not normalise. The linear baseline does not read the input cell, so its stability rests on two predictions, and it differs from the token emitters in depth of computation as well as in readout. C2S-Pythia-1b is a base model prompted with its published template and is not fine-tuned for perturbation prediction, so it is not performing the same task as CellGemma; the margin statistics address part but not all of that objection. Finally, five input cells from two cell types bound how far the per-type differences can be generalised.

## Declarations

### Ethics approval and consent to participate

Not applicable. This study analysed only publicly available data and publicly released model weights, and involved no human participants, human material or animals.

### Consent for publication

Not applicable.

### Availability of data and materials

Model weights are public at https://huggingface.co/google/cellgemma-e4b (revision 6212145e0131d3744171739ea5232afc6aaa7c76) and https://huggingface.co/vandijklab/C2S-Scale-Pythia-1b-pt (revision 830e4689d4238bbb5e2ec9a89b76e6a6d48061db). The motor neuron control profiles used as inputs are available from the Gene Expression Omnibus under accession GSE349169. The Replogle K562 Perturb-seq data used to fit the linear baseline are publicly available as described in the original publication [9]. A minimal reproducer for the half-precision failure, the layerwise instrumentation, and the precision, batch and margin harness will be deposited in a public repository on publication.

### Competing interests

The author declares no competing interests.

### Funding

This work was supported by the National Science and Technology Council (NSTC), Taiwan (grant nos. NSTC 115-2321-B-195-002 and NSTC 114-2314-B-195-012-MY3).

### Authors’ contributions

OKSL conceived the study, designed and supervised the experiments, analysed the results and wrote the manuscript. The author read and approved the final manuscript.

## Notes

https://huggingface.co/google/cellgemma-e4b

https://huggingface.co/vandijklab/C2S-Scale-Pythia-1b-pt

https://www.ncbi.nlm.nih.gov/geo/query/acc.cgi?acc=GSE349169

### Competing Interest Statement

The authors have declared no competing interest.

### Summary of Updates

This version replaces the linear comparator of version 1, a single global fit that ignored perturbation identity and whose apparent instability arose from tied values, with the published linear perturbation baseline of Ahlmann-Eltze and colleagues, fitted with cross-validated hyperparameters. All results are now reported separately for each input cell type, all CellGemma values are taken from a single run, and the interpretation of the three-model comparison has been revised accordingly. The manuscript also now engages the published argument that baseline comparisons in this field are an artefact of metric calibration.

